# CORE-QTL: A Statistical Framework for Single-cell Co-expression QTL Mapping

**DOI:** 10.64898/2026.12.18.775034

**Authors:** Yutong Liu, Jingfei Zhang, Chang Su

## Abstract

Increasing evidence suggests that genetic variants identified through genome-wide association studies (GWAS) influence disease risk by altering gene networks in specific cell types. Single-cell RNA-seq (scRNA-seq) enables co-expression quantitative trait loci (co-eQTL) analysis to identify such effects, but these analyses are challenged by the high technical noise, strong within-individual correlations, and the extreme computational demands from genome-wide testing. Here, we present CORE-QTL, a flexible statistical framework that identifies genetic effects on gene co-expression using a latent-variable model estimated with generalized estimating equations. This method accommodates technical noise and within-individual correlations, and is computationally efficient for genome-wide applications. In evaluations based on real data, CORE-QTL demonstrates better Type I error control and increased statistical power compared to existing methods, while maintaining low computational cost. Applied to scRNA-seq brain data from an Alzheimer’s disease (AD) cohort, CORE-QTL provides new evidence for microglia-specific regulatory mechanisms underlying multiple AD GWAS variants. Notably, rs72824905 may influence intracellular calcium signaling, while rs4985556 may influence JAK/STAT signaling through regulation of IL-34 abundance in microglia.

## 1. Introduction

Over the past two decades, genome-wide association studies (GWAS) have identified more than 400,000 genetic variants associated with complex traits and common diseases (Sollis et al., 2023), holding great promise for understanding disease mechanisms and informing therapeutic development (Lappalainen et al., 2024). However, this potential remains largely unrealized as the majority of GWAS variants reside in non-coding regions, whose functional impacts remain elusive. Expression quantitative trait loci (eQTL) analysis (Lonsdale et al., 2013) helps to bridge this gap by linking genetic variation to gene expression and elucidating how GWAS variants influence disease risk through gene regulatory effects.

While these eQTL studies have provided valuable insights (Lappalainen et al., 2024), most existing analyses focus on genetic effects on individual genes, often restricting to *cis* effects near the GWAS variants. Many also rely on bulk tissue data, which aggregate gene expression across functionally distinct cell types. Increasing evidence suggests, however, that GWAS variants act by regulating coordinated expression of multiple genes across the genome in a cell type-specific manner within disease-relevant cell types (Boyle, Li and Pritchard, 2017; Askarova et al., 2025; Subirana-Granés et al., 2024; Schnitzler et al., 2024). For example, a recent study on Alzheimer’s disease (AD) shows that AD risk variant rs10792832, located at the *PICALM* locus, reduces binding of the transcription factor PU.1 and alters coordinated expression of a number of genes in cholesterol synthesis and lipid droplet formation, two biological pathways with central roles in AD pathogenesis (Kozlova et al., 2025). Moreover, this network-level regulation is only seen in microglia, the brain’s resident immune cells (Hansen, Hanson and Sheng, 2018; Fujita et al., 2024). Such network-level regulatory effects are not readily captured by conventional eQTL analysis that tests each gene independently. They may also be obscured in bulk-tissue data analysis, particularly when they arise in less abundant but disease-relevant cell types.

To address these limitations, we study cell type-specific co-expression QTL (co-eQTL) that reveal genetic effects on gene co-expression networks (GCNs), captured by covariance of gene expressions. As illustrated in Figure 1, our workflow first identify co-expressed gene sets from curated biological pathways or data-driven gene modules (Figure 1a), which capture known or context-specific biological function. We then apply the methods developed in Section 2 to test associations between these gene sets and disease-associated GWAS variants in the cell type of interest, identifying variants that act as cell type-specific co-eQTL (Figure 1b). See Section 4 for more details.

**Fig 1.**
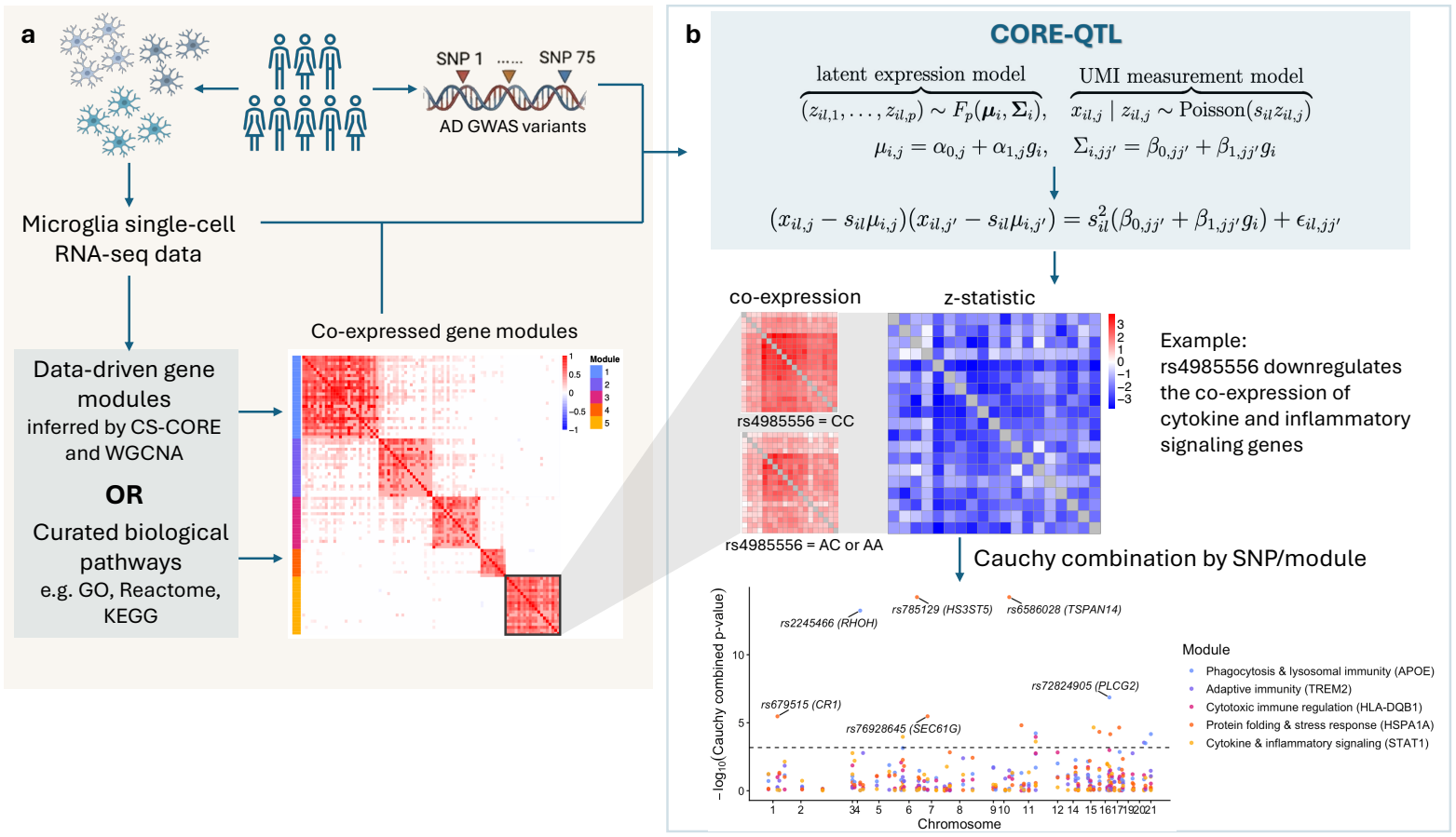
Workflow for co-eQTL mapping in the AD case study. (a) Gene sets are defined from curated pathway databases, including Gene Ontology (GO) (Ashburner et al., 2000), Reactome (Jassal et al., 2020), and Kyoto Encyclopedia of Genes and Genomes (KEGG) (Kanehisa and Goto, 2000), or from data-driven microglial gene co-expression networks. For the latter, microglial scRNA-seq data from ROSMAP are used to estimate a gene co-expression network with CS-CORE (Su et al., 2022), identify co-expressed gene modules with WGCNA (Langfelder and Horvath, 2008), and prioritize AD-related modules through GO enrichment analysis. (b) For each variant and gene pair, `CORE-QTL` produces an estimated genotype effect and an analytical p-value (z statistic). Gene-pair-level p-values are combined within each module using the Cauchy combination method to test variant–module associations. The example shows reduced co-expression among cytokine and inflammatory signaling genes in individuals with the AC or AA genotype at rs4985556. The Manhattan plot summarizes variant-module associations across the genome.

### 1.1. Data description and scientific questions

Our motivating application concerns the functional mechanisms of AD genetic risk. AD is a neurodegenerative disorder affecting more than seven million individuals in the United States (Alzheimer’s Association, 2025). Genetics play an important role in AD pathogenesis, with heritability estimates of 58-79% for late-onset AD (Sims, Hill and Williams, 2020). Accumulating evidence suggests that AD GWAS variants may exert their effects through biological pathways in microglia, the innate immune cell type in the brain (Kozlova et al., 2025; Nott et al., 2019). Recently available population-scale single-cell datasets offer a unique opportunity to study these cell type-specific, network-level effects; by profiling thousands of cells per individual and providing genotype data for hundreds of individuals, they make it possible to estimate individual-specific GCNs and test their associations with genetic variants.

We study the population-scale single-cell data of 424 individuals from the Religious Orders Study and Rush Memory and Aging Project (ROSMAP) (Bennett et al., 2018), a clinical-pathologic cohort focused on aging and dementia. In total, this dataset contains 1.51 million nuclei from the prefrontal cortex, a brain region strongly implicated in AD-related phenotypes, and includes seven major brain cell types (Fujita et al., 2024). Among these nuclei, 82,178 were annotated as microglia, with a median of 181.5 microglial nuclei per individual. Sequencing depth, measured as the total unique molecular identifier (UMI), varied substantially from 368 to 28,161. The ROSMAP dataset also provides the whole genome sequencing data for the 424 individuals, and we focus on single-nucleotide polymorphisms (SNPs).

A recent AD GWAS meta-analysis (Bellenguez et al., 2022) cataloged 75 genome-wide significant variants. Our main scientific objective is to determine whether these AD GWAS variants alter gene co-expressions in microglia and, if so, to identify the affected gene modules and biological pathways.

### 1.2. Challenges of mapping co-eQTL and our proposal

Population-scale scRNA-seq data create statistical and computational challenges for co-eQTL mapping. First, observed UMI counts are affected by technical variation and measurement error. In particular, differences in sequencing depth can induce spurious gene–gene associations, while measurement errors can attenuate estimated correlations, especially for genes with low expression levels (Su et al., 2022; Wang, Hicks and Hansen, 2022). Second, cells from the same individual are correlated (Squair et al., 2021), and both the number of cells and their sequencing depths vary substantially across individuals. Valid and efficient inference must therefore account for within-individual dependence and heteroskedasticity. Third, co-eQTL mapping is computationally demanding, as each genetic variant needs to be tested against many gene pairs. Inferential methods that rely on computationally intensive resampling (Kim et al., 2024) may not scale to population-scale datasets or genome-wide analyses.

To address these challenges, we propose `CORE-QTL`, a co-eQTL mapping framework based on a latent-variable model and generalized estimating equations (GEE) (Liang and Zeger, 1986). Building on the latent-variable model in Sarkar and Stephens (2021), we define co-expression as the covariance of latent gene expression and use a Poisson measurement model to account for high technical variation and measurement error in scRNA-seq data. We model latent covariance as a function of genetic variants and estimate the genetic effect for each gene pair using GEE, thereby accounting for correlations among cells from the same individual. The resulting estimator is robust to distributional assumptions and misspecification of the working covariance matrix and yields an analytical *p*-value, avoiding resampling-based inference. By exploiting the structure of the working covariance matrix through the Woodbury identity (Woodbury, 1950), `CORE-QTL` has the same order of computational complexity as ordinary least squares.

We compare `CORE-QTL` with existing co-eQTL mapping methods, including the Spearman correlation-based method of Li et al. (2023), referred to as `Spearman`, and `Memento` of Kim et al. (2024). Across simulations and real-data analyses, `CORE-QTL` achieves better Type I error control, higher power, and is substantially faster than `Memento`, with computation comparable to `Spearman`.

In the ROSMAP application, `CORE-QTL` links AD-associated variants at *IL34, PLCG2, SORL1*, and *TREM2* to altered gene co-expression in lysosomal, immune, and calcium-signaling pathways in microglia. For example, the AD-protective *PLCG2* variant rs72824905 was associated with altered co-expression among intracellular calcium signaling genes, suggesting a potential contribution of this pathway to its protective effect. rs4985556, an AD risk-associated stop-gain variant in *IL34*, was linked to reduced co-expression among cytokine and inflammatory genes enriched for JAK/STAT signaling.

The rest of the paper is organized as follows. Section 2 introduces the `CORE-QTL` model and inference procedure. Section 3 benchmarks `CORE-QTL` through simulation, permutation, and reproducibility analyses. Section 4 presents the AD case study, mapping microglia-specific co-eQTL and interpreting the results. Section 5 concludes with a discussion.

## 2. Model and Estimation

### 2.1. A latent-variable model

Suppose we have scRNA-seq data from *n* individuals, with *m*_*i*_ cells from individual *i* for *i ∈* [*n*] = *{*1, …, *n}*. For cell *l* from individual *i*, let ***x***_*il*_ = (*x*_*il*,1_, …, *x*_*il,p*_) and ***z***_*il*_ = (*z*_*il*,1_, …, *z*_*il,p*_) denote the UMI count and the underlying expression level of *p* genes, where the underlying gene expression level is defined as the number of RNA molecules from each gene relative to the total RNA molecules in a cell, and let *s*_*il*_ = Σ_1*≤j≤p*_ *x*_*il,j*_ denote the sequencing depth.

We consider the following latent-variable model:

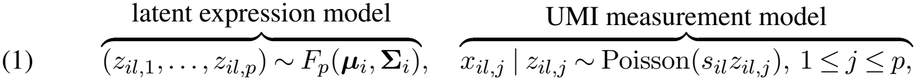

where *F*_*p*_(***µ***_*i*_, **Σ**_*i*_) denotes a *p*-variate nonnegative distribution with mean ***µ***_*i*_ and variance **Σ**_*i*_ of size *p × p*. This builds on the expression-measurement model from Sarkar and Stephens (2021) and considers a multivariate setting, so that the latent expression model characterizes co-expression among multiple genes, with potential regulation by genetic variants. Our approach needs not assume the parametric form of *F*_*p*_, accommodating scRNA-seq data across diverse biological states and conditions (Sarkar and Stephens, 2021). It also includes commonly considered distributions as special cases; for example, if *z*_*il,j*_ follows a gamma distribution, then *x*_*il,j*_ follows a negative binomial distribution. A key contribution of (1) is that it separates co-expression in the latent expression model from technical noise in the UMI measurement model. Specifically, we model subject-specific co-expression with **Σ**_*i*_, the covariance of underlying gene expression, while technical noise is captured by a Poisson model on UMI counts conditional on ***z***_*il*_, with rates scaled by sequencing depths (Svensson, 2020; Townes et al., 2019; Sarkar and Stephens, 2021).

Furthermore, we model the impact of genetic variants on the mean and covariance of underlying gene expression using the following genetic effect model for gene pair (*j, j*^*′*^):

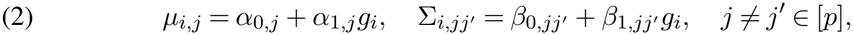

where *g*_*i*_ *∈ {*0, 1, 2*}* denotes the genotype (allele dosage) of individual *i* at the genetic variant of interest. To study its effect on **Σ**_*i*_, (2) specifies a linear model for each gene pair *j, j*^*′*^, in which 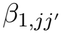 captures the effect size of *g*_*i*_ on co-expression level 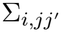, and 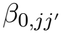 denotes the baseline co-expression level. To distinguish genetic effects on co-expression from those on mean gene expression, we additionally model the mean expression as a function of genotype, where *α*_0,*j*_ and *α*_1,*j*_ represent the baseline mean expression level and the genetic effect on mean expression, respectively. Moreover, the linear models can be easily extended to adjust for other covariates that may confound co-expression.

### 2.2. Estimation and inference based on GEE

Given observed UMI counts, sequencing depths and genotype, we aim to estimate and test for 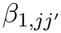 from (1)-(2), which is a challenging task. First, single-cell data typically do not follow a standard parametric distribution (Sarkar and Stephens, 2021). Hence, we avoid imposing specific distributional assumptions on *F*_*p*_, making conventional parametric likelihood-based inference inapplicable. Moreover, even under a multivariate Gamma distribution for *F*_*p*_, the marginal likelihood across *p* genes may not be analytically tractable, and the corresponding maximum likelihood estimation may suffer from convergence issues and high computational cost (Cho et al., 2023). Furthermore, statistical inference of 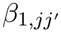 is challenging because the response variable is an estimated covariance constructed from correlated cells within individuals (Squair et al., 2021), inducing a complex dependence structure governed by higher-order moments of the underlying latent expression ***z***_*il*_.

To tackle these challenges, we propose a robust and efficient generalized estimation equation (GEE) procedure. For clarity, we present the method assuming ***µ***_*i*_ is known, which can otherwise be estimated via generalized least squares (Su et al., 2022). From (1)-(2), for cell *l* from subject *i* and gene pair (*j, j*^*′*^), it can be shown that 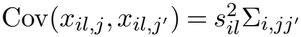. Since 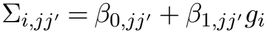, it then holds that

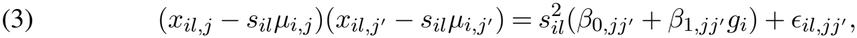

where 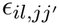 is a mean zero random variable. This regression enables an element-wise approach that infers the genetic effect on each gene pair separately. To characterize the within-individual correlations, we assume 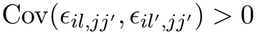 and 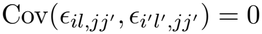 for *i* ≠ *i*^*′*^.

We focus on a gene pair and drop subscripts *j, j*^*′*^ when there is no ambiguity. Let the response vector be 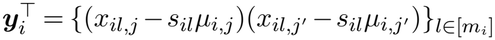, the design matrix be a *m*_*i*_ × 2 matrix 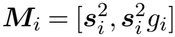 where ***s***_*i*_ = (*s*_*i*1_, …, *s*_*imᵢ*_), and 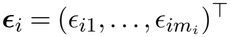. We set **V**_*i*_ as a working covariance matrix that approximates the covariance matrix of ***ϵ***_*i*_ (see Section 2.3 for details), and propose the following GEE estimator for 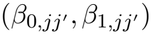:

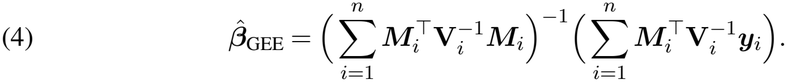

This GEE estimator has several attractive properties. First, it relies only on the moment condition implied by (1), allowing it to flexibly accommodate different forms of *F*_*p*_. Second, it accounts for within-individual correlations through the working covariance **V**_*i*_, thereby improving efficiency relative to methods that ignore within-individual dependence, including `Spearman` and `Memento` (Section 3.1). Third, 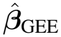 is consistent and asymptotically normal even if **V**_*i*_ is misspecified, although its variance may be large when **V**_*i*_ is poorly specified.

Next, we state the asymptotic properties of 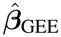. Suppose the working covariance matrix is 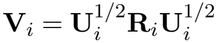, where **U**_*i*_ = diag (Var(*y*_*i*1_), …, Var(*y*_*imᵢ*_)), with diag(*a*_1_, …, *a*_*m*_) denoting the *m × m* diagonal matrix with diagonal entries *a*_1_, …, *a*_*m*_, and **R**_*i*_ is an unstructured working correlation matrix. The specifications of **U**_*i*_ and **R**_*i*_ are given in Section 2.3.

Following from standard GEE asymptotic theory of Liang and Zeger (1986), under mild regularity conditions, the estimator 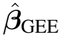 for ***β*** is consistent. Suppose all off-diagonal entries of 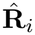 are 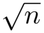-consistent given ***β***. Then, as *n → ∞*,

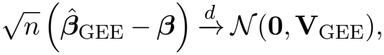

where the asymptotic covariance matrix **V**_GEE_ is given by

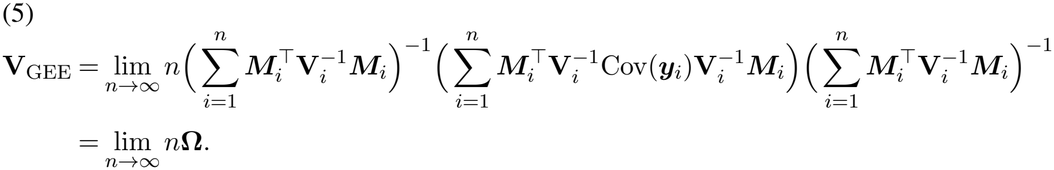

The simulation results in Section 3.1 are consistent with the predicted asymptotic behavior. In practice, the response vector ***y***_*i*_ is estimated by plugging in the moment-based estimators of *µ*_*i,j*_ and 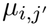 based on (2) (Su et al., 2022). To estimate **Ω**, we estimate the working covariance **V**_*i*_ via regression-based methods and Cov(***y***_*i*_) using residual-based methods, as detailed in Algorithm 1.

To determine if a genetic variant modulates the co-expression between two genes, we consider testing

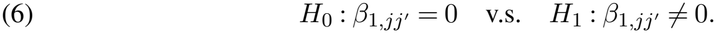

Based on (5), we test (6) through Wald inference, and evaluate the two-sided *p*-value as 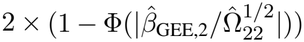, where Φ(·) denotes the cumulative distribution function of *N* (0, 1). Potential confounders in network inference (e.g., batch effects) can be adjusted by including them as covariates in the regression model (3), and similarly in the regression model for estimating ***µ***_*i*_.

Building on the tests for individual gene pairs, we further devise a procedure to determine whether a variant alters the co-expression network for a gene module. In particular, we aggregate the *p*-values from co-eQTL tests across all gene pairs in the network using the Cauchy combination method (Liu and Xie, 2020), which computes the average of Cauchy-transformed *p*-values to aggregate small effects and enhance power for detecting variant-module associations. This approach is valid under arbitrary dependence among individual *p*-values and is particularly powerful when many small effects are present but no single effect is overwhelmingly strong (Liu and Xie, 2020).

### 2.3. Algorithm and computational scalability

Here, we present the algorithm for fitting `CORE-QTL`. We specify the working covariance as 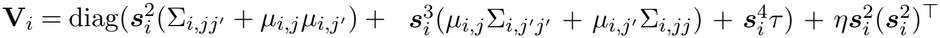, where *η* and *τ* characterize the fourth-order moments of the latent gene expression for genes *j* and *j*^*′*^. Correspondingly, we have 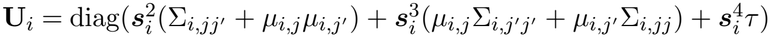 and the working correlation 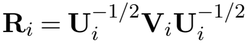. The detailed derivation motivating the specification of **V**_*i*_ is included in Section A1.1 of the Supplementary Material (Liu, Zhang and Su, 2026)), and we estimate it with residual-based regressions, *f*_*η*_(·) and *f*_*τ*_ (·) defined in Section A1.2 of the Supplementary Material (Liu, Zhang and Su, 2026)). As the estimation of ***β*** depends on **V**_*i*_’s, and vice versa, we propose to estimate ***β*** and **V**_*i*_’s iteratively. Algorithm 1 describes fitting the GEE procedure in `CORE-QTL` for co-eQTL mapping.

The computation of 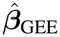 requires inverting 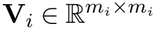 ‘s, which has a computational complexity of 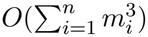 when using classical matrix inversion techniques (Golub and Van Loan, 2013). To reduce computational cost, we exploit the special structure of **V**_*i*_’s, which is a rank-one perturbation to a diagonal matrix, and apply the Woodbury matrix identity (Woodbury, 1950). This yields a closed-form expression of 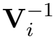, enabling fast computation of 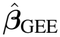 and 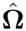, with an attractive computational complexity of 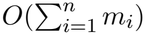, the same order as fitting ordinary least squares. The details are discussed in Section A1.3 of the Supplementary Material (Liu, Zhang and Su, 2026)).

### 2.4. Comparison with Existing Methods

As described in Section 1.2, two methods have been recently proposed for co-eQTL mapping, including `Spearman` (Li et al., 2023) and `Memento` (Kim et al., 2024). Both of them may inadequately model scRNA-seq data: `Spearman` applies Spearman correlation without modeling the measurement errors, which may lead to reduced accuracy and power (Su et al., 2022); `Memento` models both sequencing depths and measurement errors, but it assumes a multivariate hypergeometric distribution, which may be a strong assumption for general scRNA-seq data (Sarkar and Stephens, 2021). Moreover, both methods adopt a two-step procedure, which first estimates a correlation for each subject, and then associates the estimate with the genetic variant. This prevents information sharing across subjects, leading to reduced power in co-eQTL testing, while the correlation estimates have heteroskedastic errors across individuals, potentially resulting in invalid inference. Additionally, `Memento` relies on resampling for statistical inference, which is computationally intensive and therefore limits its scalability. Finally, `Spearman` cannot adjust for covariates due to reliance on Spearman correlations, while `Memento` can only adjust for categorical covariates at the subject level but not for continuous covariates or those that vary across cells, due to its stratified bootstrap procedure.

#### Algorithm 1

`CORE-QTL` for co-eQTL mapping; see Section A1.2 of the Supplementary Material (Liu, Zhang and Su, 2026)) for *f*_*η*_ and *f*_*τ*_.

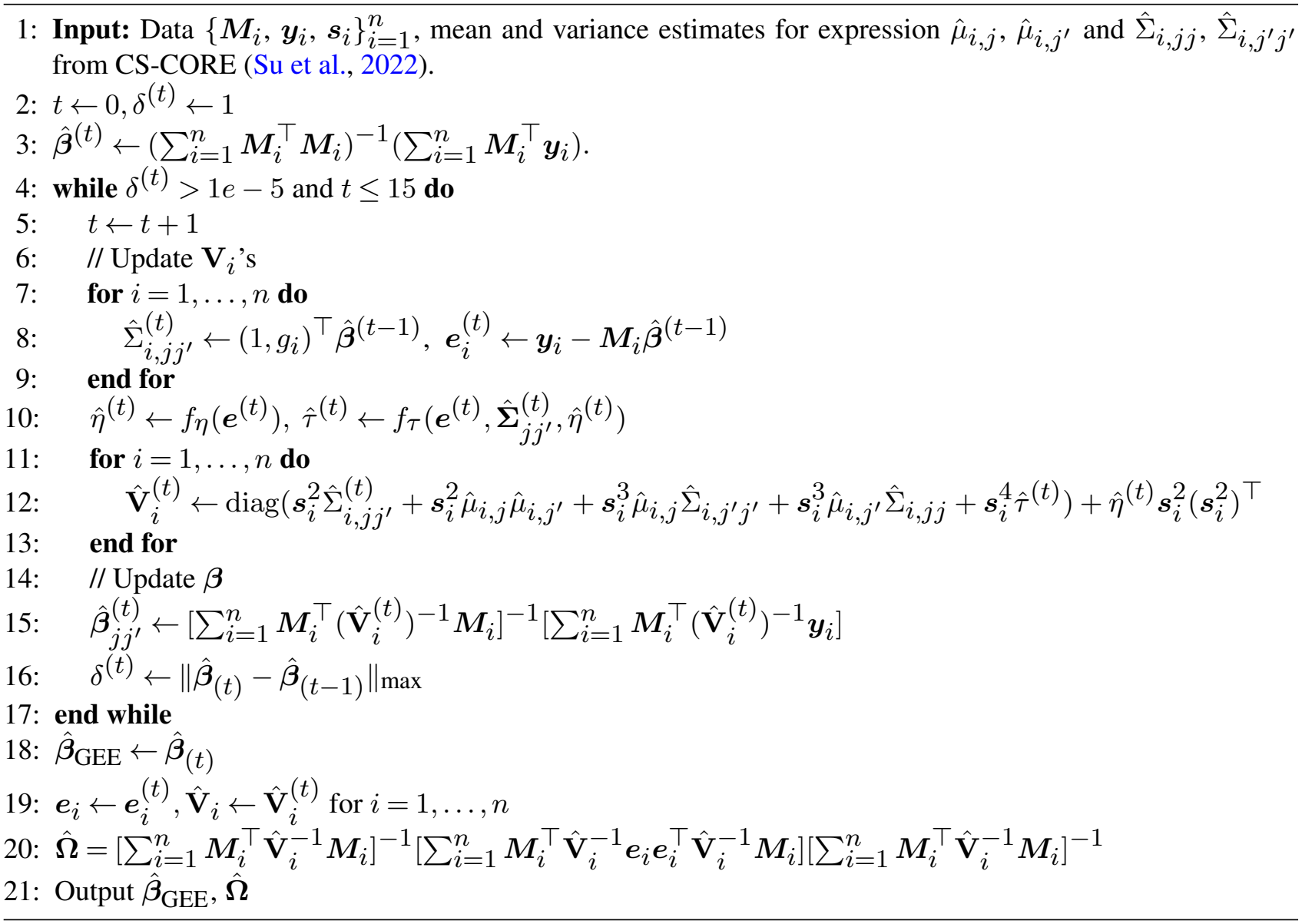

## 3. Method benchmarking

### 3.1. Simulation Experiments

To evaluate the performance of `CORE-QTL`, we designed simulation studies that emulate scRNA-seq characteristics, including technical variation, measurement error, and within-individual correlations, and compared with `Spearman` and `Memento`. We evaluated the Type I error, power, and computational cost of three methods across varying expression levels and gene module sizes.

To faithfully represent data from real single-cell studies, we set the sequencing depth, number of individuals, and number of microglial cells per individual to match those observed in the single-cell data from ROSMAP (Fujita et al., 2024; Bennett et al., 2018). We set the mean of underlying gene expression levels to those estimated for microglia from ROSMAP by sctransform (Hafemeister and Satija, 2019), and selected genes corresponding to expression ranks 100, 200, 400, 800, 1600, and 3200, to capture a broad range of expression levels. The variances were set according to the overdispersion estimates from sctransform at the specified mean expression level, and covariances were modulated by genotypes simulated as *g*_*i*_ *∼ Binomial*(2, 0.5). The latent variables ***z***_*il*_ were simulated under a hierarchical model to reflect within-individual correlations among cells, with a Gaussian copula used to simulate the covariance structure (Tian, Wang and Roeder, 2021; Sun et al., 2021). In addition to simulations of single gene pairs, we simulated co-expressed gene modules containing 10, 20, 30, 40, or 50 genes, with module-level co-expression modulated by genetic variants. The full simulation procedure is described in Algorithm S1 of the Supplementary Material (Liu, Zhang and Su, 2026)).

We first evaluated Type I error rates for co-eQTL mapping under the null setting 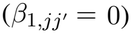 for single pairs of genes and genetic variants. Across expression levels, both `CORE-QTL` and `Spearman` maintained Type I error rates near 0.05, while `Memento` was consistently conservative (Figure 2a). This trend is further illustrated in the QQ plots (Figure S1 of the Supplementary Material, Liu, Zhang and Su, 2026), where the *p*-value distributions from `Memento` are skewed toward 1 across all tested expression levels; while the *p*-values from `CORE-QTL` and `Spearman` follow a *U* (0, 1) distribution under the null across expression levels.

**Fig 2.**
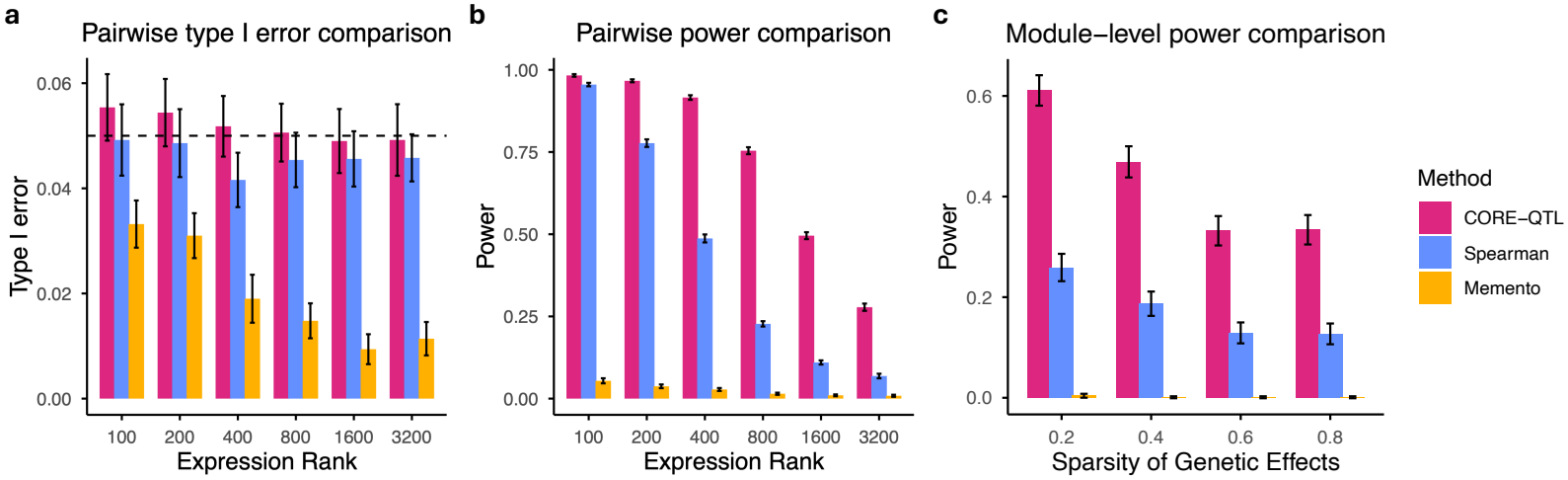
Type I error and power in single gene-pair and module-level simulations. (a) Type I error and (b) power of `CORE-QTL`, `Memento`, and `Spearman` for single gene-pair co-eQTL tests across varying mean expression levels. The x-axis shows the mean expression of the simulated gene pair, corresponding to genes at ranks 100, 200, 400, 800, 1,600, and 3,200 in mean expression. (c) Power of `CORE-QTL`, `Memento`, and `Spearman` in module-level simulations with 20%, 40%, 60%, or 80% of genetic effects set to zero, representing increasing levels of sparsity in the co-eQTL signal. Error bars indicate 95% confidence interval.

To evaluate statistical power in co-eQTL mapping, we compared the three methods under the alternative hypothesis 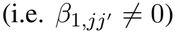 also for single pairs of genes and genetic variants, where each additional copy of the effect allele increases correlation by 0.18. While all methods exhibited reduced power with decreasing expression levels, `CORE-QTL` consistently demonstrated higher power relative to both `Memento` and `Spearman` across all expression levels considered (Figure 2b).Additionally, as the effect size of co-eQTL increased, all three methods demonstrated higher power (Table S1 of the Supplementary Material, Liu, Zhang and Su, 2026).

To evaluate module-level performance after combining pairwise association p-values using the Cauchy combination test, we simulated gene modules consisting of 30 genes with mean expression levels corresponding to expression rank 200. To represent heterogeneous co-eQTL effects with varying sparsity, we randomly selected 20%, 40%, 60%, or 80% of gene pairs and set the genetic effects on these gene pairs to zero. We further applied shrinkage toward the identity matrix to ensure positive definiteness of the resulting correlation matrices (Section A1.4 of the Supplementary Material, Liu, Zhang and Su, 2026).. Figure 2c shows that `CORE-QTL` achieved higher power than `Spearman` and `Memento` for detecting module-level co-eQTL signals under heterogeneous effects across gene pairs. Furthermore, `CORE-QTL` maintained type I error control and achieved the highest power across gene sets of varying sizes (Figure S2 of the Supplementary Material, Liu, Zhang and Su, 2026).

We further compared the runtime of three methods across expression levels. As shown in Figure 3a, both `Spearman` and `CORE-QTL` are highly efficient, with median computation time under one second, whereas `Memento` is much slower due to its bootstrapping-based inference. For example, for genes at expression rank 100, the average computation times were 0.60s and 0.10s for `CORE-QTL` and `Spearman`, respectively, compared with 15.95s for `Memento`.

**Fig 3.**
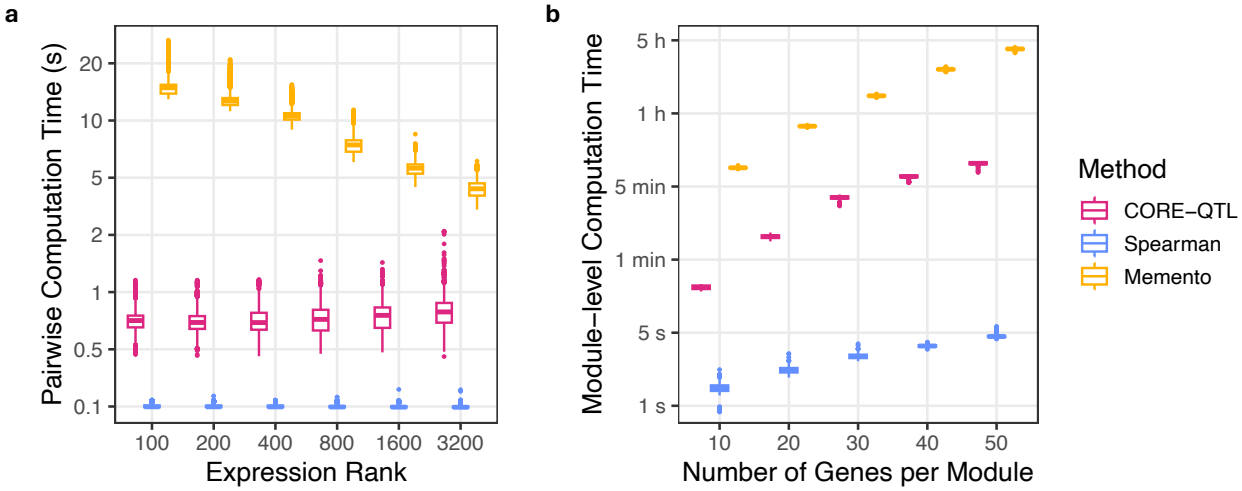
Computation time of `CORE-QTL`, `Memento`, and `Spearman` in pairwise and module-level simulations. (a) Computation time for individual gene-pair tests across varying mean expression levels, defined as in Figure 2. (b) Computation time for simulated gene modules containing 10, 20, 30, 40, or 50 genes, with gene expression simulated using parameters corresponding to expression rank 200. Boxplots summarize runtimes across 1,000 null and 1,000 alternative simulation replicates for each module size. All runtime evaluations were performed using a single core of an Intel Xeon Gold 6526Y processor.

Additionally, we evaluated the computational scalability of the three methods at the module level across module sizes. As shown in Figure 3b, computational time increased with module size for all three methods. For modules containing 10 genes, `Spearman` was the fastest, with a mean runtime of 1.41 seconds per module, followed by `CORE-QTL` at 23.43 seconds per module. In contrast, `Memento`, which relies on bootstrap-based inference, required an average of 567.32 seconds per module. All runtime evaluations were performed using a single core of an Intel Xeon Gold 6526Y processor.

### 3.2. Permutation analysis on ROSMAP Data

To further assess the Type I error control of `CORE-QTL` in real data, we performed permutation tests on ROSMAP data by permuting genotypes across individuals. For a randomly selected SNP with a minor allele frequency of 0.41, we performed 1,000 permutations across 424 individuals. In each replicate, we tested the association between the permuted SNP and 522 gene pairs from modules 1 and 5 (Table 1), and estimated empirical Type I error for each gene pair across permutations. Figure 4a shows that both `CORE-QTL` and `Spearman` maintain Type I error rates around 0.05, whereas `Memento` is conservative for most gene pairs, consistent with our simulation results in Section 3.1. `Memento` also exhibits high inflation on a subset of gene pairs, likely due to the restrictive parametric assumption.

**Fig 4.**
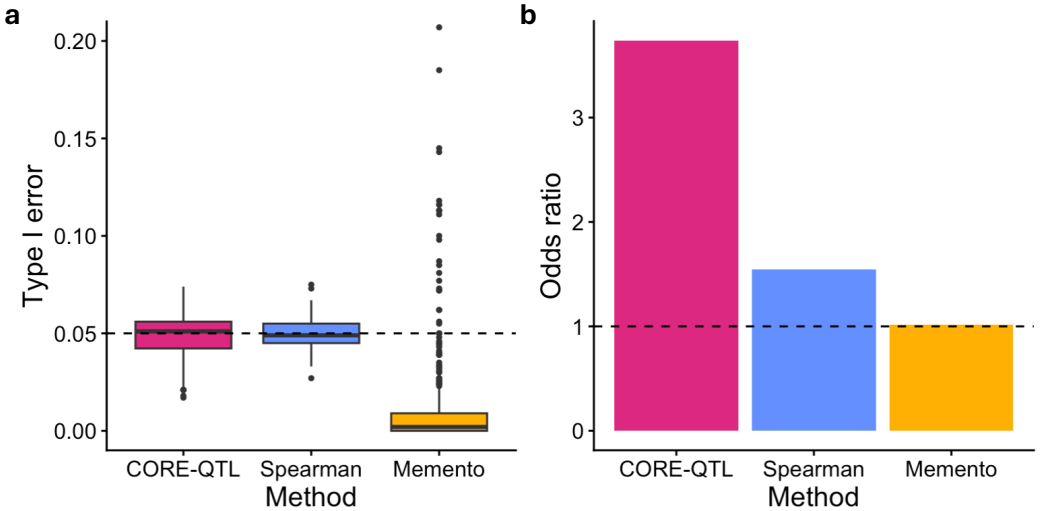
Type I error and reproducibility of co-eQTL mapping methods evaluated on ROSMAP snRNA-seq datasets (Fujita et al., 2024; Mathys et al., 2023): (a) Type I errors of 522 gene pairs in permutation analysis. The dashed horizontal line marks the nominal level of 0.05; (b) Reproducibility of significant co-eQTL discoveries (nominal p-value < 0.05) across two independent snRNA-seq datasets as evaluated by odds ratio. p-values from Fisher’s exact test for enrichment: `CORE-QTL` = 1.69 × 10^−175^, `Memento` = 0.89, `Spearman` = 1.21 × 10^−6^. The dashed horizontal line marks an odds ratio of 1.

**Table 1.** Microglia-specific co-expressed gene modules with functional enrichment, representative genes, and significantly associated AD risk variants identified by CORE-QTL, with p-values from CORE-QTL and Cauchy combination (Liu and Xie, 2020).

| Module | Functional enrichment | Representative genes | Prioritized AD risk variants |
|---|---|---|---|
| 1 | Phagocytosis & lysosomal immunity | *APOE, GRN, CTSD, PPT1* | rs74685827 (*SORL1* locus,<br>*p*-value = 6.0 × 10<sup>−5</sup>) |
| 2 | Adaptive immunity | *TREM2, CD81, C1QB, C1QC* | rs6014724 (*CASS4* locus,<br>*p*-value = 2.9 × 10<sup>−4</sup>) |
| 3 | Cytotoxic immune regulation | *B2M, HLA-DRA, HLA-DQB1* | rs6605556 (*HLA* locus,<br>*p*-value = 8.4 × 10<sup>−3</sup>) |
| 4 | Protein folding & stress response | *HSPA1A, HSPA1B, HMOX1* | rs5848 (*GRN* locus,<br>*p*-value = 2.3 × 10<sup>−5</sup>) |
| 5 | Cytokine & inflammatory signaling | *STAT1, STAT2, PARP9, PARP14* | rs4985556 (*IL34* locus,<br>*p*-value = 1.0 × 10<sup>−2</sup>) |

### 3.2. Reproducibility analysis on ROSMAP Data

We conducted a reproducibility analysis using data from Fujita et al. (2024) and another independently collected snRNA-seq dataset on brain tissues from ROSMAP (Mathys et al., 2023). The rationale is that true co-eQTL should replicate across datasets; therefore, greater cross-dataset reproducibility reflects higher power for a co-eQTL mapping method.

We tested 42,606 candidate co-eQTL constructed as follows. We selected 20 SNPs that are both microglia-specific eQTL (Fujita et al., 2024) and significant AD GWAS variants (Bellenguez et al., 2022). For each SNP, we generated candidate gene pairs by pairing its eQTL target gene with genes significantly associated with the target gene among the 5,000 most highly expressed genes. Figure 4b shows that `CORE-QTL` yielded higher odds of replication of significant co-eQTL than `Memento` or `Spearman` with a smaller *p*-value from Fisher’s exact test (`CORE-QTL` = 1.69 *×* 10^*−*175^, `Memento` = 0.89, Spearman = 1.21 *×* 10^*−*6^). This demonstrates higher reproducibility of `CORE-QTL` and provides empirical evidence, beyond simulation, of its greater statistical power to detect true co-eQTL in real single-cell data.

## 4. Case Study: Functional Interpretation of AD GWAS Variants in Microglia

AD genetic risk is most strongly enriched in microglia-specific cis-regulatory elements (Nott et al., 2019), implicating microglial pathways as key mediators of genetic effects. Yet most GWAS and eQTL studies lack cell-type resolution (Bellenguez et al., 2022; Lee et al., 2022), and recent single-cell studies still focus mainly on *cis*-effects on individual genes (Fujita et al., 2024), leaving the network-level impact of AD variants largely unexplored.

To address this gap, we conducted a case study applying `CORE-QTL` to single-cell data from microglia to map co-expressed gene modules associated with AD GWAS variants. To illustrate the flexibility of `CORE-QTL` analysis pipeline, we perform co-eQTL mapping for both curated biological pathways and data-driven gene modules. Curated gene sets capture known function in the literature, and can be obtained from resources such as Gene Ontology (GO) (Ashburner et al., 2000), Reactome (Jassal et al., 2020), and Kyoto Encyclopedia of Genes and Genomes (KEGG) (Kanehisa and Goto, 2000). In this study, we tested 660 Reactome pathways (Jassal et al., 2020) for co-eQTL associations with AD GWAS variants. In parallel, data-driven cell type-specific GCNs capture context-specific biology, and can be inferred from single-cell RNA-sequencing (scRNA-seq) data and clustered into co-expressed gene modules. We identified five microglia-specific co-expression modules from the ROSMAP data and similarly tested them for associations with AD GWAS variants. Please refer to Section 1.1 for a description of the data and Figure 1 for the analysis workflow.

### 4.1. CORE-QTL identified Reactome pathways related to AD GWAS variants

We applied `CORE-QTL` to test 75 AD GWAS variants (lead SNPs from 71 genome-wide significant loci) (Bellenguez et al., 2022) for co-eQTL associations across 660 Reactome pathways (Jassal et al., 2020) using microglial single-cell data from ROSMAP. The distribution of Cauchy-combined *p*-values showed an excess of small values (Figure S3a of the Supplementary Material, Liu, Zhang and Su, 2026), and 526 variant-pathway associations are significant under BH-adjusted *p*-value *<* 0.01. Among the 526 variant-pathway associations, 329 are related to three AD GWAS variants, rs74685827 at the *SORL1* locus, rs72824905 at the *PLCG2* locus, and rs143332484 at the *TREM2* (Figure S3b of the Supplementary Material, Liu, Zhang and Su, 2026), linking established AD-associated variants to variation in gene co-expression across multiple pathways in microglia.

As an example, the AD-protective variant rs72824905 at the *PLCG2* locus was associated with gene co-expression across multiple Reactome pathways, including NMDA receptor activation (*p*-value= 1.9 *×* 10^*−*13^), CREB phosphorylation through CaMKII activation (*p*-value= 6.1 *×* 10^*−*9^), and the Ras activation upon Ca^2+^ influx through NMDA receptor (*p*-value= 5.2 *×* 10^*−*9^). These associations highlight a related set of calcium-responsive signaling processes. To illustrate the underlying co-expression patterns, Figure 5 focuses on the association between rs72824905 (C *>* G, AD GWAS *p*-value= 8.5 *×* 10^*−*12^, OR = 0.74, (Bellenguez et al., 2022)) and the pathway Ras activation upon Ca^2+^ influx through NMDA receptor (*p*-value= 5.2 *×* 10^*−*9^). Compared with CC noncarriers, CG carriers exhibit selectively weaker correlations between NMDA receptor and calcium-signaling genes, including *GRIN2B* and *CAMK2B, GRIN2A* and *CALM2*. This association is supported by existing functional evidence. Specifically, rs72824905 is a missense variant encoding the P522R substitution in *PLCG2*. PLC*γ*2, encoded by *PLCG2*, links receptor activation to intracellular calcium signaling, and P522R modestly increases its enzymatic activity (Magno et al., 2019). Furthermore, human microglia carrying P522R show enhanced amyloid-*β* clearance and synapse preservation (Solomon et al., 2022). These results link the AD-protective *PLCG2* variant rs72824905 to altered co-expression in NMDA-dependent calcium-Ras signaling, suggesting a potential contribution of this pathway to its protective effect in microglia.

**Fig 5.**
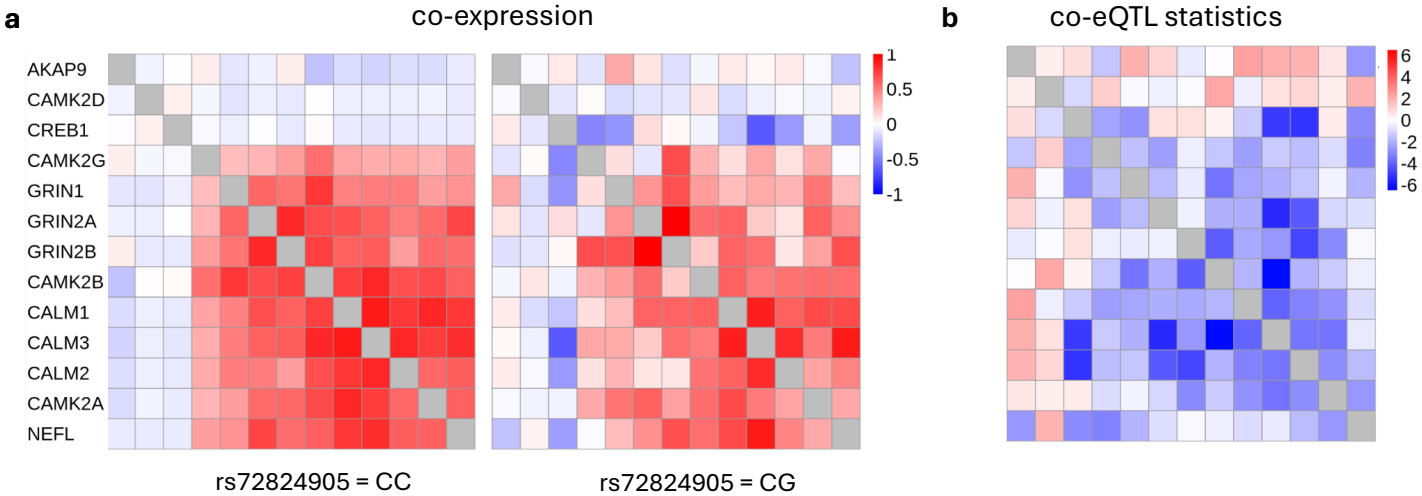
AD risk variant rs72824905 is associated with altered gene co-expression in the pathway Ras activation upon Ca^2+^ influx through NMDA receptor from Reactome (Jassal et al., 2020): (a) Gene co-expression matrices estimated using CS-CORE separately for subjects grouped by their rs72824905 genotype (CC and CG, here C is the reference allele and G is the AD-protectie alternative allele). There is no subjects with GG genotype in the dataset. Diagonal entries are shown in gray; (b) `CORE-QTL` test statistics for associations between rs72824905 genotype and co-expression of gene pairs within this pathway. Each block represents one test.

`CORE-QTL` also highlighted rs74685827 at the *SORL1* locus as associated with intracellular trafficking and lysosomal function, including the ER-Phagosome pathway (*p*-value= 9.0 *×* 10^*−*9^), Lysosome Vesicle Biogenesis (*p*-value=1.1 *×* 10^*−*8^). These findings are consistent with the established role of *SORL1* in endosomal sorting and experimental evidence that its deficiency impairs lysosomal enzyme trafficking and degradation of phagocytosed substrates in human microglia (Campion, Charbonnier and Nicolas, 2019; Andersen, Rudolph and Willnow, 2016; Mishra et al., 2025). For rs143332484, which encodes the R62H substitution in *TREM2*, significant associations included Clathrin-mediated endocytosis (*p*-value= 8.2 *×* 10^*−*9^), and TNFR1-induced proapoptotic signaling (*p*-value= 1.4 *×* 10^*−*9^). These associations suggest potential links to endocytic trafficking and inflammatory signaling, broadly compatible with the role of *TREM2* in microglial ligand sensing and experimental evidence that R62H alters amyloid-*β*-induced signaling (Lessard et al., 2018).

To evaluate the consistency of `CORE-QTL` results with existing GWAS and TWAS results on AD, we tested whether the significant Reactome pathways were enriched for AD GWAS (Schwartzentruber et al., 2021) and TWAS (Lin and Su, 2026) genes. One-sided Fisher’s exact tests identified 37 pathways with nominal enrichment *p <* 0.05, including interferon-*γ* signaling, and MHC class II antigen presentation (Figure S3c of the Supplementary Material, Liu, Zhang and Su, 2026), and they were overrepresented among significant variant-pathway associations (odds ratio = 1.99; nominal Fisher’s exact *p* = 1.65 *×* 10^*−*5^). This suggests that the functions identified from co-eQTL analyses are in agreement with previous results from AD genetics or eQTL analyses. Nevertheless, `CORE-QTL` focuses on genetic regulation of co-expression, and the unique findings from `CORE-QTL` may reveal additional functions as potentially regulated by AD genetics.

### 4.2. Inference of the microglia-specific GCN

In addition to curated Reactome pathways (Jassal et al., 2020), we further study data-driven gene modules using microglial single-cell data, which represent functions specific to the microglial context. We constructed microglia-specific co-expressed gene modules as follows: we first estimated the microglia-specific GCN using CS-CORE (Su et al., 2022), a statistical method that infers cell type-specific co-expression while addressing the noise and technical variation in single-cell data. We applied CS-CORE while adjusting for key confounders, including the first three genotype principal components, age at death, sex, post-mortem interval, and study cohort (Fujita et al., 2024). Using the GCN estimates from CS-CORE, we then applied WGCNA (Langfelder and Horvath, 2008) to identify co-expressed gene modules. To characterize the biological pathways represented by each gene module, we performed Gene ontology (GO) enrichment analysis (Ashburner et al., 2000) and tested the over-representation of GO terms.

Figure 6a,b displays five microglia-specific co-expressed gene modules and their enrichment for AD-relevant biological pathways, with a summary provided in Table 1. Notably, these gene modules contain many known AD risk genes (Table 1). For example, *APOE*, involved in amyloid-*β* clearance, apoptotic cell removal, and lipid transport in the brain (Podleśny-Drabiniok, Marcora and Goate, 2020), is found in module 1, associated with phagocytosis and lysosomal immunity. *TREM2*, encoding a microglial receptor modulated by inflammation (Olufunmilayo and Holsinger, 2022), is found in module 2, linked to adaptive immunity. Similarly, *HLA-DQB1*, encoding a human leukocyte antigen that affects inflammatory cytokine release (Zheng et al., 2025), is found in module 3, related to cytotoxic immune regulation.

**Fig 6.**
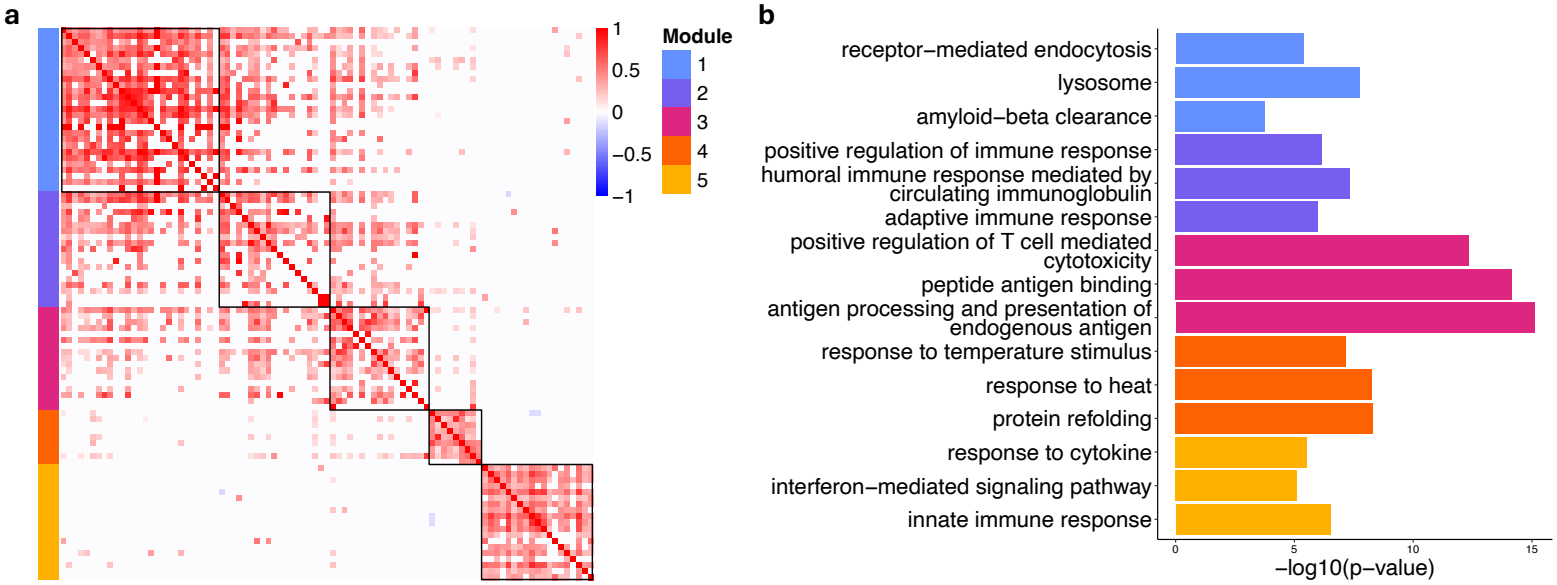
(a) Co-expression across five microglia-specific gene modules identified by CS-CORE (Su et al., 2022) and WGCNA (Langfelder and Horvath, 2008); (b) Gene ontology (GO) enrichment (Ashburner et al., 2000) results for five modules in (a). The x-axis shows the -log_10_ p-values from Fisher’s exact test for the overlap between gene modules and genes annotated to a GO term, and the y-axis lists significantly enriched GO terms (molecular functions, biological processes, and cellular components).

Given the significant enrichment of AD-related biological pathways and the overlap with AD genes in these modules, we hypothesize that AD GWAS variants may contribute to disease risk by regulating these co-expressed gene modules in microglia. Hence, our case study below focuses on testing the association between GWAS variants and these modules.

### 4.3. CORE-QTL identified microglia-specific gene modules underlying the functional mechanisms of AD GWAS variants

We again tested the association between the 75 AD GWAS variants (Bellenguez et al., 2022) and five microglia-specific gene modules in Table 1. We applied `CORE-QTL` while adjusting for all covariates in Section 1.1, and adopted the procedure in Section 2.2 to assess the overall significance of a variant in modulating a co-expressed gene module.

`CORE-QTL` identified multiple AD GWAS variants with significant regulatory effects on these microglia-specific gene modules, such as rs785129 (HS3ST5 locus) for protein folding and stress response genes, and rs2245466 (RHOH locus) for phagocytosis and lysosomal immunity genes (Figure 1b), revealing potential disease-causing mechanisms in microglia. For example, Figure 7 shows that the AD risk variant rs4985556 (C *>* A, AD GWAS *p*-value= 6.0 *×* 10^*−*10^, OR=1.07 (Bellenguez et al., 2022)) significantly downregulates gene co-expression in module 5 (`CORE-QTL` *p*-value= 1.0 *×* 10^*−*2^), which is enriched for cytokine and inflammatory signaling pathways (Table 1). This is consistent with existing literature: rs4985556 is a stop gained variant for *IL34*, encoding Interleukin 34 (IL-34). IL-34 functions as a cytokine that activates the JAK/STAT signaling pathway (Truong et al., 2018; Lin et al., 2019), thereby modulating the expression of pro-inflammatory cytokines and chemokines. Consistent with this mechanism, module 5 is enriched for key components of the JAK/STAT pathway, including *STAT1* and *STAT2* (Philips et al., 2022), as well as genes implicated in JAK/STAT-associated immune responses, such as *PARP9* and *PARP14* (Iwata et al., 2016). Together, `CORE-QTL` suggests a potential association between rs4985556 and AD risk in microglia, involving altered *IL34* expression and changes in IL-34-mediated cytokine and inflammatory signaling pathways.

**Fig 7.**
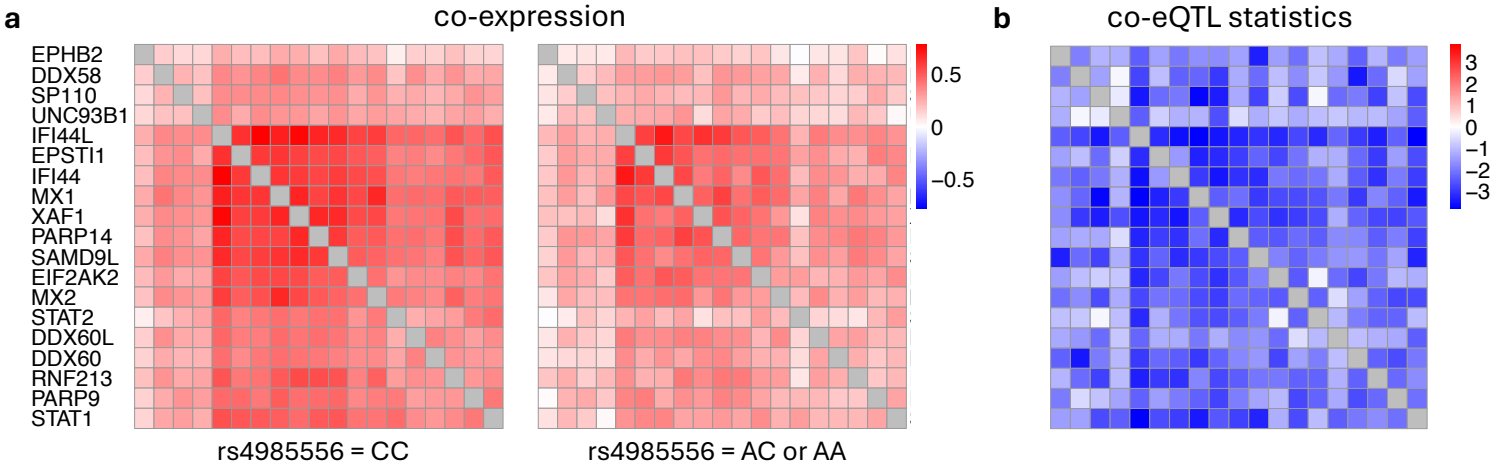
AD risk variant rs4985556 downregulates co-expression of module 5 (cytokine & inflammatory signaling) in microglia: (a) Gene co-expression matrices for module 5, estimated using CS-CORE separately for subjects grouped by their rs4985556 genotypes (CC, AC or AA, where C is the reference allele and A is the alternative allele). Diagonal entries are set to gray. (b) `CORE-QTL` test statistics for associations between rs4985556 genotype and co-expression of gene pairs within module 5. Each block represents one test.

In addition, we highlight two variant-module associations at *SORL1* locus and *CASS4* locus. Consistent with our result in Section 4.1, rs74685827 (*SORL1* locus) is also found associated with the lysosomal immunity pathway (module 1, *p*-value= 6.0 *×* 10^*−*5^). This concordance across independently defined curated and data-driven gene sets provides convergent evidence for lysosome-related co-expression effects at the *SORL1* locus.

Another example is the association between rs6014724 (*CASS4* locus) and the adaptive immunity pathway (module 2, *p*-value= 2.9 *×* 10^*−*4^). *CASS4* encodes a scaffolding protein that interacts with PTK2B (Beck et al., 2014; Deneka, Korobeynikov and Golemis, 2015), and regulates downstream immune pathways associated with *TREM2*, including antigen presentation and T cell–related responses (Olufunmilayo and Holsinger, 2022). Genetic variation at the *CASS4* locus may perturb this scaffolding function, thereby impairing signaling required for efficient antigen presentation and lysosomal processing. Consistently, rs6014724 is associated with module 2, which contains *TREM2* and is enriched for adaptive immunity genes (Table 1).

In summary, compared with conventional functional studies that focus on single genes in bulk brain tissues, this case study using `CORE-QTL` advances existing research by uncovering microglia-specific network-level functional pathways regulated by AD GWAS variants, providing more precise and mechanistically informative insights into their regulatory effects. These findings offer evidence that can motivate experimental validation and have potential implications for therapeutic development in AD.

## 5. Discussion

We introduced `CORE-QTL`, a new statistical framework for cell type-specific co-eQTL mapping using scRNA-seq data. By modeling genetic regulation of covariance with a latent-variable model and leveraging GEE for statistical inference, `CORE-QTL` achieves higher power and controlled false-positive rates compared to existing approaches. `CORE-QTL` also provides a computationally scalable implementation. Applying `CORE-QTL` to microglia from an AD cohort, we identified associations of rs72824905 at the *PLCG2* locus with altered co-expression in NMDA-dependent calcium-Ras signaling Reactome pathways and of rs4985556 at *IL34* with reduced co-expression among genes involved in JAK/STAT-related inflammatory signaling. rs74685827 at the *SORL1* locus showed concordant lysosome-related associations across curated pathways and data-driven modules.

This work highlights the importance and feasibility of moving beyond single-gene analyses toward network-level characterization of GWAS variants, particularly in disease-relevant cell types. The network-level, genome-wide genetic effects (also referred to as *trans* effects) have been increasingly shown to underlie complex diseases (Liu, Li and Pritchard, 2019; Li, Li and Liu, 2026). By directly modeling genetic effects on co-expressed gene modules, `CORE-QTL` identifies regulatory effects that are difficult to capture with *cis*-gene-centric or bulk-data-based approaches. As population-scale single-cell datasets continue to expand, `CORE-QTL` offers a timely and effective tool for uncovering network-level genetic regulation in specific cell types.

Beyond genetics, `CORE-QTL` can be applied to test the association between co-expression and other variables, such as disease status or clinical traits, enabling investigation of how gene co-expression may underlie diverse biological and clinical phenomena. The framework can also be extended to single-cell chromatin accessibility data to model co-accessibility or enhancer-gene association as modulated by genetic or other factors (Su et al., 2025). In addition to accounting for technical variation and measurement error, the latent-variable regression accommodates both individual- and cell-level covariates, reducing confounding and enhancing biological interpretability. In contrast, `Spearman` lacks this capability due to reliance on Spearman correlations, and `Memento` can only adjust for categorical covariates due to its stratified bootstrap procedure.

`CORE-QTL` models covariance and its association with genetic variants, while co-expression may also refer to correlations in gene expression. As covariance depends on both variance and correlation, we may also extend (3) to test for variant-variance associations and exclude overlapping signals to focus on correlation changes associated with genetic variants.

Testing co-eQTL genome-wide is computationally infeasible and statistically underpowered due to the high multiple testing burden. Instead, we recommend first identifying disease-relevant co-expressed gene modules using CS-CORE (Su et al., 2022) and WGCNA (Langfelder and Horvath, 2008), and then performing co-eQTL mapping within these modules. This strategy aggregates information across genes with coherent biological functions, enhancing both the statistical power and biological interpretability of co-eQTL discoveries.

For the case study, several directions may further elucidate the mechanisms underlying AD GWAS variants. First, our analysis focused primarily on microglia, whereas other brain cell types may also contribute to the genetic architecture of AD (Murdock and Tsai, 2023; Fujita et al., 2024). Extending the analysis to additional cell types could provide a broader view of cell type-specific regulatory effects. Second, integrating GWAS signals with cell type-specific eQTL data and epigenomic annotations, such as scATAC-seq-derived chromatin accessibility (Gamache et al., 2023), may offer a more comprehensive characterization of the regulatory mechanisms linking genetic variation to molecular pathways. Finally, our analysis relied on lead GWAS variants without accounting for linkage disequilibrium; incorporating fine-mapping (Wang et al., 2020; Weissbrod et al., 2020) approaches could help prioritize putative causal variants within associated loci and guide downstream functional validation.

With its high power and computational scalability, we expect `CORE-QTL` is well positioned to analyze the emerging population-scale single-cell datasets and systematically uncover co-eQTL that elucidate the network-level regulatory mechanisms underlying GWAS variants, thereby bridging genetic discoveries with disease biology.

## Supporting information

Supplement derivations, figures and table.

## Acknowledgments

We thank the ROSMAP project for their permission to access the snRNA-seq and genotype data in the project. The results published here are in whole or in part based on data obtained from the AD Knowledge Portal.

## SUPPLEMENTARY MATERIAL

### Supplementary Material

Additional methodological derivations, computational algorithms, simulation settings, and supplementary figures and tables from the analysis.

### Data and code vailability

WGS and snRNA-seq data from the ROSMAP study are available on Synapse with accession codes syn11724057, syn53366818, and syn52293417. The `CORE-QTL` method is implemented as an R package available at https://github.com/ytliu36/CORE-QTL. All analysis code used to reproduce the results reported in this manuscript is available at https://github.com/ytliu36/CORE-QTL_analysis.

### Statement on AI use

The authors used ChatGPT (GPT-4 and 5-series models, OpenAI) during manuscript preparation to assist with language polishing; the authors take full responsibility for the final manuscript.

