## Supplement derivations, figures and table. for "CORE-QTL: A Statistical Framework for Single-cell Co-expression QTL Mapping"


### A1. Supplementary Methods.

A1.1. *Specification of* $\mathbf{V}_i$. Here, we describe the specification of $\mathbf{V}_i$ using the same notation as in the main text. To ease exposition, we drop the subscripts for genes $j, j'$ when there is no ambiguity and define $\eta_i := \mathrm{Cov}[(z_{il,j} - \mu_{i,j})(z_{il,j'} - \mu_{i,j'}), (z_{il',j} - \mu_{i,j})(z_{il',j'} - \mu_{i,j'})]$, $\omega_i := \mathrm{Var}[(z_{il,j} - \mu_{i,j})(z_{il,j'} - \mu_{i,j'})]$, and $\tau_i := \omega_i - \eta_i$. To see how $\mathbf{V}_i$ approximates the covariance matrix of $\boldsymbol{\epsilon}_i$ in the latent-variable regression, we let $\tilde{x}_{il,j} = x_{il,j} - s_{il}\mu_{i,j}$ and $\tilde{z}_{il,j} = z_{il,j} - \mu_{i,j}$, and derive $\mathrm{Var}(\epsilon_{il})$ and $\mathrm{Cov}(\epsilon_{il}, \epsilon_{il'})$ analytically:

$$
\begin{aligned}
\mathrm{Var}(\epsilon_{il}) &= \mathrm{Var}(\tilde{x}_{il,j}\tilde{x}_{il,j'}) \\
&= \mathrm{Var}[\mathbb{E}(\tilde{x}_{il,j}\tilde{x}_{il,j'} \mid z_{il,j}, z_{il,j'})] + \mathbb{E}[\mathrm{Var}(\tilde{x}_{il,j}\tilde{x}_{il,j'} \mid z_{il,j}, z_{il,j'})] \\
&= \mathrm{Var}(s_{il}^2\tilde{z}_{il,j}\tilde{z}_{il,j'}) + \mathbb{E}[\mathrm{Var}(\tilde{x}_{il,j} \mid z_{il,j})\mathrm{Var}(\tilde{x}_{il,j'} \mid z_{il,j'}) \\
&\quad + \mathrm{Var}(\tilde{x}_{il,j} \mid z_{il,j})\mathbb{E}^2(\tilde{x}_{il,j'} \mid z_{il,j'}) + \mathrm{Var}(\tilde{x}_{il,j'} \mid z_{il,j'})\mathbb{E}^2(\tilde{x}_{il,j} \mid z_{il,j})] \qquad (*) \\
&= s_{il}^4\mathrm{Var}[\tilde{z}_{il,j}\tilde{z}_{il,j'}] + s_{il}^2\mathbb{E}(z_{il,j}z_{il,j'}) + s_{il}^3\mathbb{E}(z_{il,j}\tilde{z}_{il,j'}^2) + s_{il}^3\mathbb{E}(z_{il,j'}\tilde{z}_{il,j}^2) \\
&= s_{il}^4\mathrm{Var}[\tilde{z}_{il,j}\tilde{z}_{il,j'}] + s_{il}^2\mathbb{E}(z_{il,j}z_{il,j'}) + s_{il}^3\mathbb{E}[(\mu_{i,j} + \tilde{z}_{il,j})\tilde{z}_{il,j'}^2] + s_{il}^3\mathbb{E}[(\mu_{i,j'} + \tilde{z}_{il,j'})\tilde{z}_{il,j}^2] \\
&\approx s_{il}^4(\eta_i + \tau_i) + s_{il}^2(\Sigma_{i,jj'} + \mu_{i,j}\mu_{i,j'}) + s_{il}^3(\mu_{i,j}\Sigma_{i,j'j'} + \mu_{i,j'}\Sigma_{i,jj}), \qquad (**)
\end{aligned}
$$

$$
\begin{aligned}
\mathrm{Cov}(\epsilon_{il}, \epsilon_{il'}) &= \mathrm{Cov}(\tilde{x}_{il,j}\tilde{x}_{il,j'}, \tilde{x}_{il',j}\tilde{x}_{il',j'}) \\
&= \mathrm{Cov}[\mathbb{E}(\tilde{x}_{il,j}\tilde{x}_{il,j'} \mid z_{il,j}, z_{il,j'}), \mathbb{E}(\tilde{x}_{il',j}\tilde{x}_{il',j'} \mid z_{il',j}, z_{il',j'})] \\
&\quad + \mathbb{E}[\mathrm{Cov}(\tilde{x}_{il,j}\tilde{x}_{il,j'}, \tilde{x}_{il',j}\tilde{x}_{il',j'} \mid z_{il,j}, z_{il,j'}, z_{il',j}, z_{il',j'})] \\
&= s_{il}^2 s_{il'}^2\mathrm{Cov}(\tilde{z}_{il,j}\tilde{z}_{il,j'}, \tilde{z}_{il',j}\tilde{z}_{il',j'}) + 0 \qquad (*) \\
&= s_{il}^2 s_{il'}^2\eta_i,
\end{aligned}
$$

where $(*)$ follows from the conditional independence between Poisson distributions in the latent-variable model, and $(**)$ omits $\mathbb{E}(\tilde{z}_{il,j}\tilde{z}_{il,j'}^2)$ and $\mathbb{E}(\tilde{z}_{il,j'}\tilde{z}_{il,j}^2)$ as a simplifying assumption in the working covariance.

Although $\eta_i$ and $\tau_i$ may vary across individuals, we assume them constant in the working covariance and denote them by $\eta$ and $\tau$. Accordingly, $\mathbf{V}_i$ is specified as:

$$
\text{(S1)} \quad \mathbf{V}_i = \mathrm{diag}(\boldsymbol{s}_i^2(\Sigma_{i,jj'} + \mu_{i,j}\mu_{i,j'}) + \boldsymbol{s}_i^3(\mu_{i,j}\Sigma_{i,j'j'} + \mu_{i,j'}\Sigma_{i,jj}) + \boldsymbol{s}_i^4\tau) + \eta\boldsymbol{s}_i^2(\boldsymbol{s}_i^2)^\top,
$$

where $\mathrm{diag}(\cdot)$ maps a vector to its corresponding diagonal matrix. This specification approximates the true covariance matrix of $\boldsymbol{\epsilon}_i$ and accounts for within-individual correlations in regression, enabling efficient estimators and powerful statistical tests.

#### A1.2. *Estimation of $\eta$ and $\tau$.*

As $\mathbf{V}_i$ in (S1) approximates $\mathrm{Cov}(\boldsymbol{\epsilon}_i)$, we estimate $\eta$ and $\tau$ with residual-based regressions:

$$\epsilon_{il}\epsilon_{il'} = s_{il}^2 s_{il'}^2 \eta + \gamma_{ill'}, \tag{S2}$$

$$\epsilon_{il}^2 = s_{il}^4(\eta + \tau) + s_{il}^3(\mu_{i,j}\Sigma_{i,j'j'} + \mu_{i,j'}\Sigma_{i,jj}) + s_{il}^2(\Sigma_i + \mu_{i,j}\mu_{i,j'}) + \xi_{il}, \tag{S3}$$

where $\gamma_{ill'}$ and $\xi_{il}$ are random variables with mean 0. We use weighted least squares (WLS) to estimate $\eta$ and $\tau$, where we set the weights for (S2) to be $\mathrm{Var}(x_{il,j})\mathrm{Var}(x_{il,j'})\mathrm{Var}(x_{il',j})\mathrm{Var}(x_{il',j'})$, which is equal to the variance of $\gamma_{ill'}$ when $z_{il,j}$'s are independent across cells and genes; and set the weights for (S3) to be $\mathrm{Var}(x_{il,j})^2\mathrm{Var}(x_{il,j'})^2$. As $\epsilon_{il}$ is unknown, we plug in $e_{il}$, the residual from the latent-variable regression, to compute the WLS estimators. Letting $\phi_{il,j} = \mathrm{Var}(x_{il,j}) = s_{il}^2\Sigma_{i,jj} + s_{il}\mu_{i,j}$, the WLS estimators in Algorithm 1 are defined as follows:

$$f_\eta(\boldsymbol{e}) = \Big(\sum_{i=1}^n \sum_{l \neq l' \in C_i} \frac{e_{il}e_{il'}s_{il}^2 s_{il'}^2}{\phi_{il,j}\phi_{il',j}\phi_{il,j'}\phi_{il',j'}}\Big) / \Big(\sum_{i=1}^n \sum_{l \neq l' \in C_i} \frac{s_{il}^4 s_{il'}^4}{\phi_{il,j}\phi_{il',j}\phi_{il,j'}\phi_{il',j'}}\Big),$$

$$\begin{aligned} f_\tau(\boldsymbol{e}, \boldsymbol{\Sigma}_{jj'}, \eta) = &\Big(\sum_{i=1}^n \sum_{l \in C_i} \frac{(e_{il}^2 - s_{il}^2(\Sigma_{i,jj'} + \mu_{i,j}\mu_{i,j'}) - s_{il}^3(\mu_{i,j}\Sigma_{i,j'j'} + \mu_{i,j'}\Sigma_{i,jj}))s_{ic}^4}{\phi_{il,j}^2\phi_{il,j'}^2}\Big) \\ &/ \Big(\sum_{i=1}^n \sum_{l \in C_i} \frac{s_{il}^8}{\phi_{il,j}^2\phi_{il,j'}^2}\Big) - \eta, \end{aligned}$$

where $C_i$ denotes the set of cells from individual $i$. If the algorithm fails to converge within 15 iterations, we stabilize the optimization by truncating extreme weights to the first and third empirical quartiles.

#### A1.3. *Fast computation of GEE estimators using the Woodbury formula.*

We note that as defined in (S1), $\mathbf{V}_i \in \mathbb{R}^{m_i \times m_i}$ is a rank-one perturbation to a diagonal matrix, and there exists a simple analytical form for $\mathbf{V}_i^{-1}$ based on the Woodbury formula (Woodbury, 1950). Specifically, for a matrix $\boldsymbol{X} = \boldsymbol{A} + \boldsymbol{u}\boldsymbol{v}^\top$, where $\boldsymbol{X}, \boldsymbol{A} \in \mathbb{R}^{n \times n}, \boldsymbol{u}, \boldsymbol{v} \in \mathbb{R}^{n \times 1}$, $\boldsymbol{X}^{-1} = \boldsymbol{A}^{-1} - \dfrac{\boldsymbol{A}^{-1}\boldsymbol{u}\boldsymbol{v}^\top\boldsymbol{A}^{-1}}{1 + \boldsymbol{v}^\top\boldsymbol{A}^{-1}\boldsymbol{u}}$. Setting $\boldsymbol{X} = \mathbf{V}_i, \boldsymbol{A} = \mathrm{diag}(\boldsymbol{s}_i^2(\Sigma_{i,jj'} + \mu_{i,j}\mu_{i,j'}) + \boldsymbol{s}_i^3(\mu_{i,j}\Sigma_{i,j'j'} + \mu_{i,j'}\Sigma_{i,j}) + \boldsymbol{s}_i^4\tau), \boldsymbol{u} = \boldsymbol{s}_i^2, \boldsymbol{v} = \boldsymbol{s}_i^2\eta$, we have

$$\mathbf{V}_i^{-1} = \mathrm{diag}(\boldsymbol{w}_i) - \frac{\eta}{1 + \eta\boldsymbol{w}_i^\top\boldsymbol{s}_i^4}(\boldsymbol{w}_i \circ \boldsymbol{s}_i^2)(\boldsymbol{w}_i \circ \boldsymbol{s}_i^2)^\top, \tag{S4}$$

where $\circ$ denotes the Hadamard product, and $\boldsymbol{w}_i := 1/(\boldsymbol{s}_i^2(\Sigma_{i,jj'} + \mu_{i,j}\mu_{i,j'}) + \boldsymbol{s}_i^3(\mu_{i,j}\Sigma_{i,j'j'} + \mu_{i,j'}\Sigma_{i,jj}) + \boldsymbol{s}_i^4\tau)$. This greatly simplifies the computational complexity of evaluating the GEE estimators :Let $\boldsymbol{d}_i := (1, g_i)^\top \in \mathbb{R}^{2 \times 1}$ and $b_i := \dfrac{\eta}{1 + \eta\boldsymbol{w}_i^\top\boldsymbol{s}_i^4}$. Note that $\boldsymbol{M}_i = \boldsymbol{s}_i\boldsymbol{d}_i^\top$. It can be shown that

$$\sum_{i=1}^n \boldsymbol{M}_i^\top\mathbf{V}_i^{-1}\boldsymbol{M}_i = \sum_{i=1}^n [\boldsymbol{w}_i^\top\boldsymbol{s}_i^4 - b_i(\boldsymbol{w}_i^\top\boldsymbol{s}_i^4)^2]\boldsymbol{d}_i\boldsymbol{d}_i^\top, \tag{S5}$$

$$\sum_{i=1}^n \boldsymbol{M}_i^\top\mathbf{V}_i^{-1}\boldsymbol{y}_i = \sum_{i=1}^n [\boldsymbol{y}_i^\top(\boldsymbol{w}_i \circ \boldsymbol{s}_i^2) - b_i(\boldsymbol{w}_i^\top\boldsymbol{s}_i^4)(\boldsymbol{y}_i^\top(\boldsymbol{w}_i \circ \boldsymbol{s}_i^2))]\boldsymbol{d}_i, \tag{S6}$$

and the computational complexity of (S5)-(S6) is $O(\sum_{i=1}^n m_i)$. This is substantially lower than the naive approach, which requires explicit matrix inversion with complexity $O\left(\sum_{i=1}^n m_i^3\right)$ (Golub and Van Loan, 2013), dominated by the cost of inverting each $\mathbf{V}_i$.

**Algorithm S1** Simulating gene counts with a co-eQTL effect (Section A1.5). $\Phi$ denotes the cumulative distribution function of standard normal distribution, and $\Gamma(x; \mu, \sigma^2)$ denotes the quantile of a Gamma distribution with mean $\mu$ and variance $\sigma^2$ evaluated at value $x$.

**Input:** Sequencing depth $\{s_{il}\}_{i=1,l=1}^{n,m_i}$, mean and overdispersion of underlying expression levels $\{\boldsymbol{\mu}_j\}_{j=1}^{p}$, $\{\boldsymbol{\theta}_j\}_{j=1}^{p}$, proportion of individual-level covariance $\pi \in (0,1)$.<br>
// Simulate genotype<br>
$g_i \sim \text{Binomial}(2, 0.5)$ for $i = 1, \ldots, n$<br>
// Assign variance and covariance based on ROSMAP data<br>
$\Sigma_{i,jj} = \mu_{i,j}^2/\theta_j$ for $i = 1, \ldots, n$, $j = 1, \ldots, p$<br>
$\Sigma_{i,jk} = \Sigma_{i,kj} = \rho(g_i)\sqrt{\Sigma_{i,jj}\Sigma_{i,kk}}$, $1 \leq j < k \leq p$, $\rho(g_i) = 0$ under the null hypothesis, $\rho(g_i)$ is a linear function of $g_i$ under the alternative hypothesis<br>
$\mathbf{\Psi}_i \leftarrow \mathbf{D}_i^{-1/2}\mathbf{\Sigma}_i\mathbf{D}_i^{-1/2}$, where $\mathbf{D}_i = \text{diag}(\mathbf{\Sigma}_i)$, for $i = 1, \ldots, n$<br>
// Simulate latent expression levels with Gaussian copula (Tian, Wang and Roeder, 2021)<br>
**for** $i = 1, \ldots, n$ **do**<br>
  $(z_{i,1}^*, ..., z_{i,p}^*) \sim \mathcal{N}(0, \mathbf{\Psi}_i)$<br>
  $z_{i,j} \leftarrow \Gamma(\Phi(z_{i,j}^*); \mu_{i,j}, \pi\Sigma_{i,jj})$, $1 \leq j \leq p$<br>
  **for** $l = 1, \ldots, m_i$ **do**<br>
    $(z_{il,1}^*, ..., z_{il,p}^*) \sim \mathcal{N}(0, \mathbf{\Psi}_i)$<br>
    $z_{il,j} \leftarrow \Gamma(\Phi(z_{il,j}^*); z_{i,j}, (1-\pi)\Sigma_{i,jj})$, $1 \leq j \leq p$<br>
  **end for**<br>
**end for**<br>
// Simulate observed UMI count<br>
$x_{il,j} \mid z_{il,j} \sim \text{Poisson}(s_{il}z_{il,j})$ for $l = 1, \ldots, m_i$, $i = 1, \ldots, n$, $1 \leq j \leq p$

A1.4. *Simulation Setting and Algorithm.* We set $\Sigma_{i,jj} = \mu_{i,j}^2/\theta_j$ to capture the mean-variance dependency commonly observed in sequencing data. The parameters $\theta_j$ represent gene-specific overdispersion and are chosen to match the overdispersion estimated by sctransform on ROSMAP snRNA-seq data (Fujita et al., 2024; Hafemeister and Satija, 2019). We use these as input to Algorithm S1 to simulate gene counts with covariance modulated by genetic variants.

We performed 5,000 simulation replicates for pairwise evaluating empirical type I rates and empirical power. We specified $\rho(g_i)$ as the product of the genetic effect size and the genotype dosage. For pairwise analyses, we set the effect size to 0.18 and additionally considered 0.3 and 0.5 to examine the impact of effect size on power. For module-level analyses, we set the effect size to 0.2, with varying entries set to 0 and shrinkage applied in sparsity analysis. Specifically, after setting the genetic effects for 20%, 40%, 60%, or 80% of gene pairs to zero, we applied shrinkage toward the identity matrix, $\mathbf{\Psi}_i^* = (1-\kappa)I + \kappa\mathbf{\Psi}_i$, using a common shrinkage coefficient $\kappa \in (0,1]$ across genotype-specific correlation matrices. We chose $\kappa$ such that the minimum eigenvalue of each resulting correlation matrix was strictly positive. This procedure preserves the unit diagonal, the imposed sparsity pattern of genetic effects, and the relative magnitudes of genotype-dependent differences in correlations.

Consistent with the pairwise simulation results in Section 3.1, `CORE-QTL` and `Spearman` maintained well-controlled Type I error after Cauchy combination across modules containing 10, 20, 30, 40, and 50 genes, whereas `Memento` was conservative (Figure S2a). Under the alternative, `CORE-QTL` and `Spearman` achieved power close to 1 across all evaluated module sizes, while `Memento` showed lower power (Figure S2b).

A1.5. *Details on Algorithm S1.* Here we show that the proposed simulation Algorithm S1 generates pairs of single-cell gene counts that approximately follow the latent-variable model and capture the within-individual correlation in hierarchical single-cell data.

First, in Algorithm S1 the observed counts are generated as

$$(z_{i,1}, z_{i,2}) \sim \mathrm{F}_{\text{ind}}(\boldsymbol{\mu}_i, \pi\boldsymbol{\Sigma}_i), \tag{S7}$$

$$(z_{il,1}, z_{il,2})|(z_{i,1}, z_{i,2}) \sim \mathrm{F}_{\text{cell}}((z_{i,1}, z_{i,2}), (1-\pi)\boldsymbol{\Sigma}_i), \tag{S8}$$

$$x_{il,j} \mid z_{il,j} \sim \text{Poisson}(s_{il} z_{il,j}), \tag{S9}$$

for $i = 1, \ldots, n$, $l = 1, \ldots, m_i$, $j = 1, 2$, where (S9) agrees with the UMI measurement model in (**??**). It therefore suffices to verify that for $l = 1, \ldots, m_i$ and $i = 1, \ldots, n$ the latent expression satisfies

$$\mathbb{E}(\boldsymbol{z}_{il}) = \boldsymbol{\mu}_i, \quad \mathrm{Cov}(\boldsymbol{z}_{il}) = \boldsymbol{\Sigma}_i. \tag{S10}$$

Based on the Gaussian copula (Tian, Wang and Roeder, 2021; Sun et al., 2021) and conditional expectation, we derive the mean, variance and covariance of latent expression as follows:

$$\mathbb{E}(z_{il,j}) = \mathbb{E}\{\mathbb{E}(z_{il,j} \mid z_{i,j})\} = \mu_{i,j}. \tag{S11}$$

$$\begin{aligned}
\mathrm{Var}(z_{il,j}) &= \mathrm{Var}(\mathbb{E}(z_{il,j} \mid z_{i,j})) + \mathbb{E}(\mathrm{Var}(z_{il,j} \mid z_{i,j})) = \mathrm{Var}(z_{i,j}) + (1-\pi)\Sigma_{i,jj} \\
&= \pi\Sigma_{i,jj} + (1-\pi)\Sigma_{i,jj} = \Sigma_{i,jj}.
\end{aligned} \tag{S12}$$

$$\begin{aligned}
\mathrm{Cov}(z_{il,j}, z_{il,j'}) &= \mathrm{Cov}(\mathbb{E}(z_{il,j} \mid z_{i,j}), \mathbb{E}(z_{il,j'} \mid z_{i,j'})) + \mathbb{E}(\mathrm{Cov}(z_{il,j}, z_{il,j'} \mid z_{i,j}, z_{i,j'})) \\
&\approx \pi\Sigma_{i,jj'} + (1-\pi)\Sigma_{i,jj'} = \Sigma_{i,jj'}.
\end{aligned} \tag{S13}$$

Hence, it verifies that Algorithm S1 simulates data that approximately follow (**??**).

In addition, the hierarchical simulation of individual- and cell-level expression induces realistic within-individual correlation, as commonly seen in population-scale single-cell data. Specifically, for two cells $l$ and $l'$ from the same individual $i$, the induced covariance between gene counts is:

$$\begin{aligned}
\mathrm{Cov}(x_{il,j}, x_{il',j'}) &= \mathrm{Cov}(\mathbb{E}(x_{il,j} \mid z_{il,j}), \mathbb{E}(x_{il',j'} \mid z_{il',j'})) + \mathbb{E}(\mathrm{Cov}(x_{il,j}, x_{il',j'} \mid z_{il,j}, z_{il',j'})) \\
&= \mathrm{Cov}(z_{il,j}, z_{il',j'}) \\
&= \mathrm{Cov}(\mathbb{E}(z_{il,j} \mid z_{i,j}), \mathbb{E}(z_{il',j'} \mid z_{i,j'})) + \mathbb{E}(\mathrm{Cov}(z_{il,j}, z_{il',j'} \mid z_{i,j}, z_{i,j'})) \\
&= \mathrm{Cov}(z_{i,j}, z_{i,j'}) \approx \pi\Sigma_{i,jj'}.
\end{aligned} \tag{S14}$$

Consequently, cells sampled from the same individual are not independent, reproducing a key feature of real single-cell datasets.

### A2. Supplementary Figures and Tables.

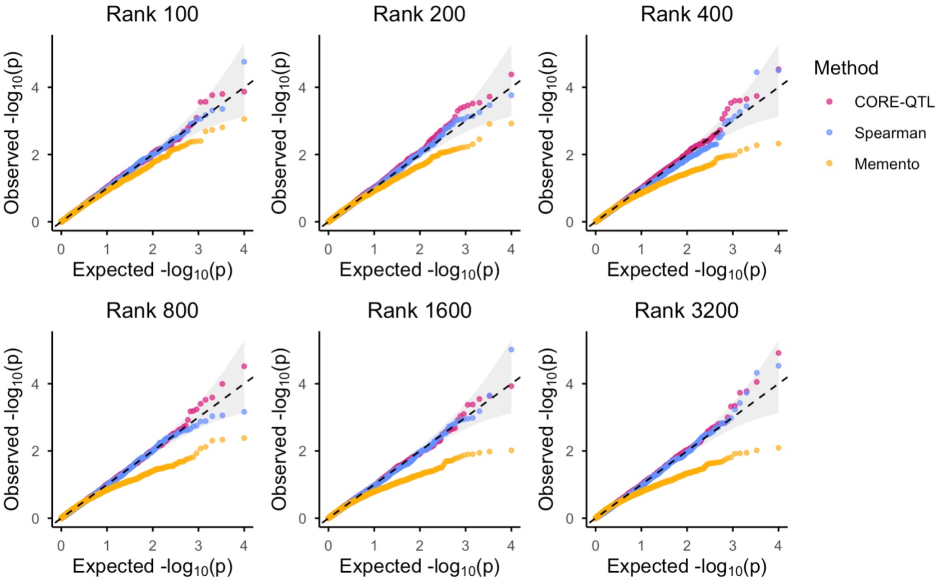


FIG S1. *Quantile-quantile (QQ) plots comparing observed p-values of `CORE-QTL`, `Memento`, and `Spearman` versus expected p-values under the null hypothesis across gene pairs with varying mean expression. Mean expression levels are defined similarly as in Figure **??**. Confidence bands denote the 95% region expected if the p-values are uniformly distributed.*

TABLE S1
*Power across expression levels at different effect sizes. Mean expression levels are defined similarly as in Figure **??**. Power is calculated under alternative hypothesis $\beta_{1,jj'} \neq 0$ where $\beta_{1,jj'}$ is set such that each additional allele increases correlation by 0.18, 0.3, 0.5, respectively. Values are reported as mean $\pm$ standard error.*

| Method | Effect Size | Expression Rank | | | | | |
|---|---|---|---|---|---|---|---|
| | | 100 | 200 | 400 | 800 | 1600 | 3200 |
| `CORE-QTL` | 0.18 | $0.983 \pm 0.002$ | $0.967 \pm 0.002$ | $0.916 \pm 0.004$ | $0.754 \pm 0.005$ | $0.496 \pm 0.005$ | $0.278 \pm 0.006$ |
| | 0.30 | $1.000 \pm 0.000$ | $1.000 \pm 0.000$ | $1.000 \pm 0.000$ | $0.991 \pm 0.001$ | $0.897 \pm 0.004$ | $0.623 \pm 0.006$ |
| | 0.50 | $1.000 \pm 0.000$ | $1.000 \pm 0.000$ | $1.000 \pm 0.000$ | $1.000 \pm 0.000$ | $0.999 \pm 0.000$ | $0.961 \pm 0.003$ |
| `Spearman` | 0.18 | $0.955 \pm 0.003$ | $0.777 \pm 0.006$ | $0.487 \pm 0.006$ | $0.227 \pm 0.004$ | $0.110 \pm 0.003$ | $0.069 \pm 0.004$ |
| | 0.30 | $1.000 \pm 0.000$ | $0.993 \pm 0.001$ | $0.895 \pm 0.004$ | $0.513 \pm 0.005$ | $0.216 \pm 0.004$ | $0.109 \pm 0.005$ |
| | 0.50 | $1.000 \pm 0.000$ | $1.000 \pm 0.000$ | $0.999 \pm 0.000$ | $0.916 \pm 0.003$ | $0.506 \pm 0.005$ | $0.209 \pm 0.006$ |
| `Memento` | 0.18 | $0.054 \pm 0.004$ | $0.037 \pm 0.003$ | $0.027 \pm 0.002$ | $0.015 \pm 0.002$ | $0.010 \pm 0.001$ | $0.009 \pm 0.002$ |
| | 0.30 | $0.103 \pm 0.004$ | $0.065 \pm 0.004$ | $0.036 \pm 0.003$ | $0.016 \pm 0.002$ | $0.010 \pm 0.001$ | $0.011 \pm 0.002$ |
| | 0.50 | $0.201 \pm 0.005$ | $0.129 \pm 0.006$ | $0.065 \pm 0.004$ | $0.027 \pm 0.003$ | $0.011 \pm 0.002$ | $0.011 \pm 0.002$ |

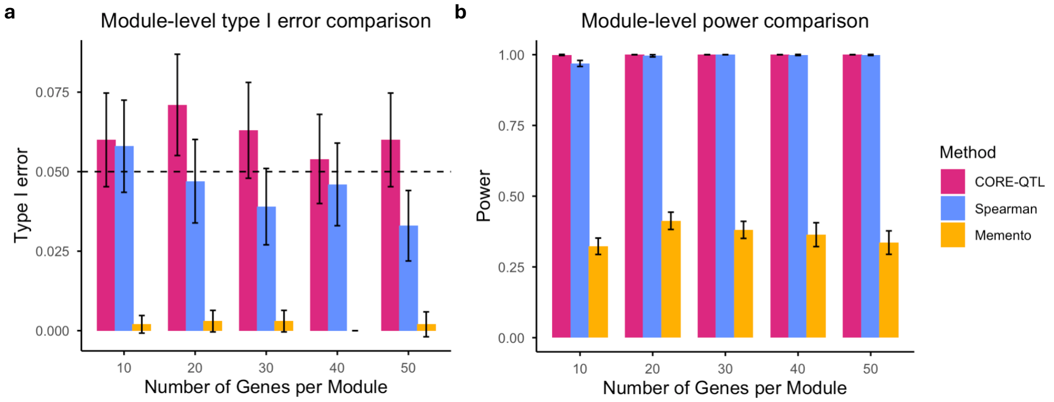


FIG S2. *Type I error (a) and power (b) of* `CORE-QTL`, `Memento`, *and* `Spearman` *across simulated gene modules of varying sizes (10, 20, 30, 40, and 50 genes). Error bars indicate 95% confidence interval.*

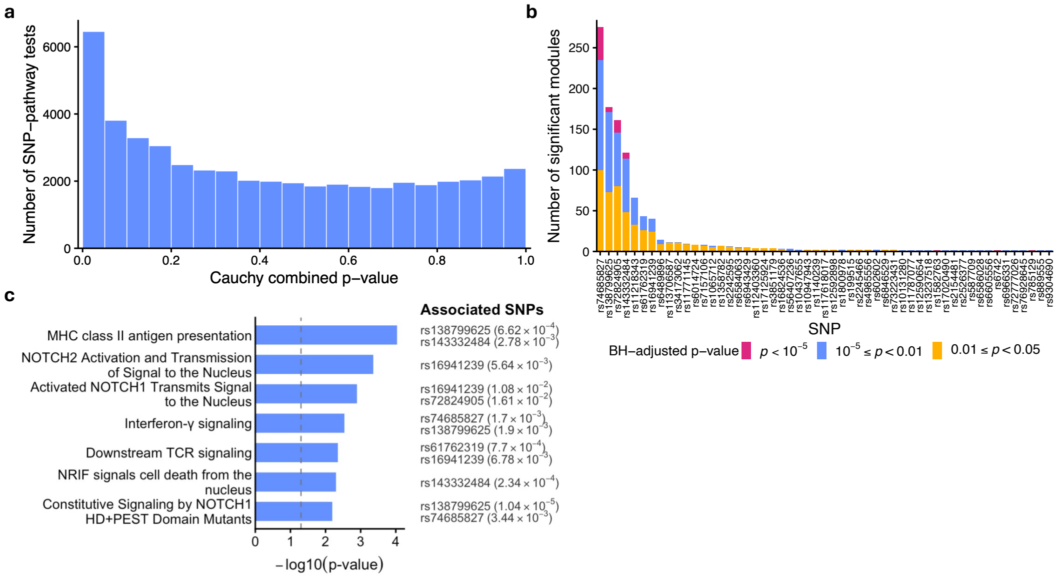


FIG S3. *Co-eQTL mapping across Reactome pathways. (a) Distribution of Cauchy-combined p-values for co-eQTL tests of 75 AD GWAS variants (Bellenguez et al., 2022) across 660 Reactome pathways (Jassal et al., 2020). (b) Numbers of significant pathway for each SNP, ordered by the total number of associations with BH-adjusted* $p < 0.05$*. SNPs without significant associations are omitted. (c) AD-gene enrichment in the Reactome pathways. Bar lengths represent* $-\log_{10}$ *enrichment p-values from one-sided Fisher's exact tests. The dashed line marks nominal enrichment* $p = 0.05$*. The most significant associated SNPs per pathway are listed to the right.*
